# Key Interaction Networks for Structural and Hydration Influences in Proteins (KINSHIP): A Unified Graph-Theory Analysis Framework

**DOI:** 10.64898/2026.12.19.775498

**Authors:** Alfie-Louise R. Brownless, Dariia Yehorova, Stephen A. Raj, Rachel Pinto, Peter M. Kasson, Shina Caroline Lynn Kamerlin

## Abstract

Protein function is regulated by complex networks of molecular interactions, providing the structure and flexibility necessary for correct folding, motion, and in the case of enzymes, catalysis. Understanding and quantifying these interactions, for instance through the creation of residue interaction networks (RINs) or solvent interaction networks, has become extremely popular. However, there remain few tools for unified complete network analysis in proteins and other macromolecules. We present here a new tool, KINSHIP (Key Interactions Networks for Structural and Hydration Influences in Proteins), unifying the Key Interactions Finder (KIF), Key Interactions Networks (KIN), and WatCon methods for comprehensive network analysis. KINSHIP further includes a new method, ProteinPathNetwork, which classifies allosteric impact of residues distal to a region of interest. To demonstrate the usage of KINSHIP, we identify interactions vital to DNA binding in the MarA and Rob transcription factors, identify residues of importance in allosteric regulation of the PDZ3 domain, and pinpoint differences in water solvation networks differentiating oxidation potential in the PTP1B and ShufPTP phosphatases. In doing so, we showcase KINSHIP as an effective tool for comprehensive network analysis across a variety of macromolecular systems. KINSHIP is open-source software licensed under a GPL3.0 license and available at https://github.com/kamerlinlab/KINSHIP.

## Introduction

Protein structure, folding and dynamics are governed by complex networks of inter- and intra-molecular interactions, which collectively regulate biological function (1–7). Beyond a cellular context, protein and water interaction networks can be manipulated for drug discovery, and for biotechnological applications (8). Thus, being able to track such interactions, and weight their relative importance, has both fundamental biochemical, biomedical, and biotechnological relevance. While protein-residue evolutionary dynamics has long been studied using sequence based approaches (see *e.g.*, refs. (9–14), among others), more recently, there has been great interest in using network models in general (15–18), and, in particular, residue interaction networks (RIN) to characterize protein non-covalent interaction networks (8, 19, 20).

RINs, which have also been referred to as protein contact networks (PCN) (21), provide a graph-based representation of protein structure, where the nodes of the graph represent the individual residues, and the graph edges represent (at a minimum, salt bridges, hydrogen bonding interactions and hydrophobic) non-covalent interactions (22–24). Given the growing interest in the field, there are a wide range of RIN-based tools for network analysis of biomolecules, spanning standalone applications, webservers, programming language packages and application plugins (see *e.g.*, refs. (8, 19–21, 23, 25–28), as just some examples). Further, with the rise of machine learning, there has been the emergence of strategies for using RIN-derived metrics as embeddings to predict and characterize complex biological properties, such as large conformational changes (29). However, we note that RIN tools for studying multi-state structures at all remain limited in availability (28, 30, 31), and currently only Key Interaction Networks (KIN (32)) and DyNoPy (21) also take into account the evolutionary dynamics of protein interaction networks.

Graph-based approaches are not only useful for modeling residue-interaction networks, but the same philosophy can also be extended to study protein water networks, and conserved water-mediated interactions (33–37). Such interactions have been extensively studied, with numerous sources describing the complex impact of water molecules on protein structure and function (8, 35, 38–42). Water molecules can play structural roles by forming tight-hydrogen bonding interactions with buried protein residues (43, 44), act as hydrophobic recognition motifs (39, 42), and/or dynamically lubricate protein domains to increase the ease of large conformational transitions (38; 41). Although routinely omitted from simulation analysis, the structural and dynamical impacts of these water molecules cannot be overstated. Especially in the context of drug discovery applications, ligand-water interactions make substantive contributions to ligand binding affinities (35), with mutations having the capacity to reduce ligand affinity by orders of magnitude solely due to alteration of water networks, even when the same mutations do not perceivably impact overall protein structure or protein-ligand interactions (40). In this context, it has been suggested that the well-described sequence-structure-function paradigm should be shifted to a structure-hydration-function paradigm, to account for the crucial impact of protein-water interfaces towards broader structural and functional characteristics (45). Consequently, a plethora of tools have been developed to facilitate water-water and water-protein network analyses, including but not limited to WaterMap (46), Grid Inhomogeneous Solvation Theory (GIST (47)), AquaMMapS (48), and 3D-RISM (49). However, once again, these tools cannot capture the evolutionary dynamics of water networks in proteins, with the exception of WatCon (37), which can address this issue directly, and WatFinder (36), which can indirectly consider structural homologs through the *SignDy* (50) module of ProDy (51).

To harness graph-theory for probing protein dynamics and evolution (8; 24), we recently developed three standalone tools, Key Interactions Finder (KIF (52)), Key Interaction Networks (KIN (32)), and WatCon (37), to identify dynamically important protein interaction networks, characterize their evolutionary conservation, and map functionally important water networks. Here, we integrate and expand these tools into a modular post-simulation and structural graph-theory analysis package, KINSHIP (Key Interaction Networks for Structural and Hydration Influences in Proteins, **Figure 1**), available for free download on GitHub (https://github.com/kamerlinlab/KINSHIP) under the Gnu General Public License v3.0 (GPLv3). KINSHIP encompasses the following functionality: (1) Analysis of allosteric and residue interaction pathways, integrating KIF (52) alongside a new module, “Protein Path Networks”. (2) Evolutionary conservation mapping, integrating KIN (32). (3) Hydration and solvent network analysis, integrating WatCon (37). (4) Protein-ligand interaction energy decomposition, incorporating symmetry adapted perturbation theory (SAPT) calculations (53–55). We present here an overview of the KINSHIP workflow and architecture, as well as demonstrating its application to three exemplar systems.

**Figure 1.**
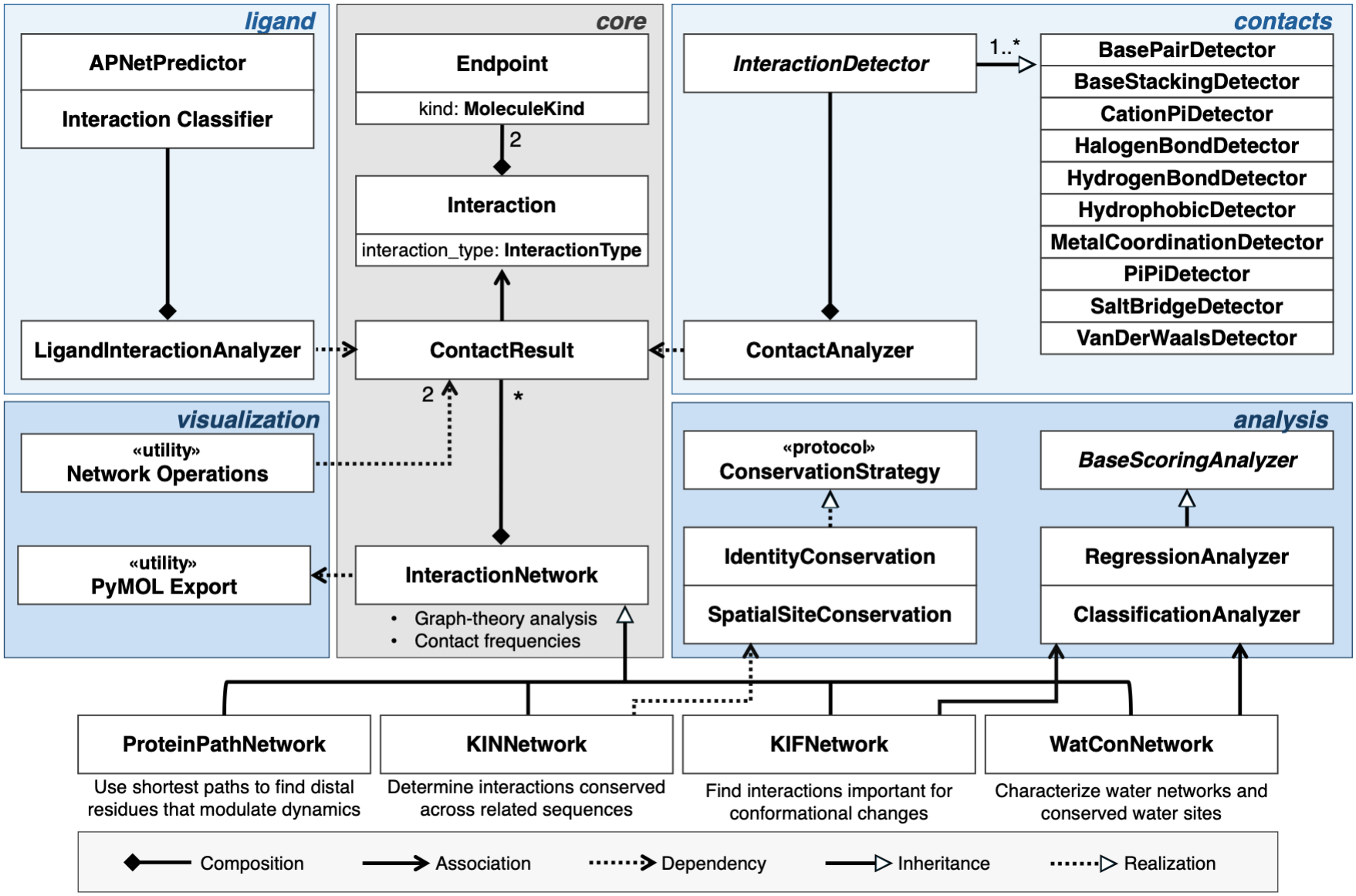
Architecture of the KINSHIP Python package. Layout follows standard Unified Modeling Language (UML) formatting.

## Methods

### KINSHIP Architecture and Key Improvements

KINSHIP has been designed to consolidate prior network analysis based tools from our lab (KIF (52), KIN (32), and WatCon (37)) within a single user-friendly modular framework, with streamlined workflows and unified data structures (**Figure 1**). In the process, we have made several software improvements, as well as integrating new capabilities for analyzing protein-ligand interactions and mapping protein allostery. These are summarized below:

1. **All-in-one use**: KINSHIP uses a Python API to directly compute contacts upon initialization of protein or water network, rather than requiring an initial Comma-Separated Values (CSV) file of contacts to be written and provided as input.
2. **Improved serialization of contact data**: Contacts can now be saved as JavaScript Object Notation (JSON), Hierarchical Data Format version 5 (HDF5), or pickle files, allowing for user flexibility in output file format.
3. **Built-in multi-network operations**: Multi-network analysis has been streamlined and simplified by allowing common network operations such as consensus filtering, network merging and pairwise difference calculations across homologous networks to be performed directly in KINSHIP, rather than requiring external helper tools (see *e.g.*, the KIN (32) implementation for comparison).
4. **Improved memory usage**: A significant bottleneck in WatCon analysis (37) was excessive memory usage when calculating water contacts. This has been improved by writing per-frame contact data to disk to keep only the current frame contact data in memory, strict limitations on contact collections given a provided “active_region” system subset, and heavier guardrails to avoid unwanted excessive memory usage, allowing for water network calculations across larger systems.
5. **Faster contact calculation:** A new vectorized contact mode has been added to increase the speed of residue interaction calculations.
6. **Binary and continuous scoring**: KINSHIP allows for both binary and continuous scoring protocols, allowing for merging of KIF-based (52) analyses, which often require smooth functions, with KIN-based (32) analyses, which benefit from binary scores. These protocols have also been extended to water-network analyses, so that all three modules can be scored consistently within the KINSHIP framework.
7. **Integrated target variable calculations**: The new KIFNetwork implementation of KIF (52) provides direct integration with MDAnalysis (56; 57) to extract per-frame structural observables used as target variables for regression/classification models, rather than requiring a separate classification input file. This capability has additionally been extended to WatConNetwork within KINSHIP, allowing for state-dependent water-network scoring.
8. **Improved calculation of water cluster interactions**: The user is now provided the option of scoring water interactions by individual water molecules, or by water hotspot sites defined as “pseudo-residues”, allowing for dynamics involving exchanging water sites to be easily tracked throughout all downstream network and scoring modules.
9. **Unified graph metrics**: Topological graph metrics such as graph entropy, characteristic path length (CPL), clustering coefficients, and shortest path length previously implemented in WatCon (37), are now available across KIF, KIN, and WatCon network analyses.
10. **More consistent visualization settings**. Rather than having separate visualization settings per package, PyMOL (58) export formats have now been unified across all functionalities. In particular, interactions are no longer colored differently based on whether they were calculated using KIF (52) or KIN (32), as all network models are integrated into one analysis package.
11. **Nucleic acid support**: KINSHIP extends beyond protein and water networks to now include support for nucleic acid network analysis (including canonical base-stacking and base-pairing interactions) as well as characterizing intermolecular contacts between nucleic acids and proteins, ligands, or solvent.
12. **Ligand support:** KINSHIP interfaces with AP-Net (59) to allow for F-SAPT-based (60) interaction scoring. While coverage is currently constrained to the atom types parameterized in the pre-trained AP-Net/AP-Net2 models, (59; 61) we expect this to expand in future releases as broader parameterization becomes available.
13. **Contact maps and contact-CV correlation analysis:** KINSHIP can summarize systems as a residue-by-residue heatmap of contact occupancy. It can also rank every protein and nucleic-acid contact by the Pearson correlation between its per-frame score and a user defined collective variable (CV), showing which contacts form and break along that coordinate.

### ProteinPathNetworks

In addition to the general software updates described in the previous section, KINSHIP also includes a new module for analyzing allosteric interactions, “ProteinPathNetwork” (PPN, **Figure 1**). PPN represents a protein as a single connected graph, whose edges capture both noncovalent residue-residue interactions, as well as local connectivity among sequentially adjacent residues. Within this graph, there exist paths of connections that run through the protein, which can be used to identify and describe the allosteric networks that regulate the conformational ensemble of the structure (**Figure 2**). There exist a variety of computational approaches that determine allosteric or functional residues from a protein graph using graph centrality parameters such as closeness and betweenness (see e.g., refs. (25, 62–67), among others). PPN expands on these approaches by introducing a distance-weighted, sink-normalized betweenness formulation coupled with a randomized null model, to balance local *vs.* long-range path contributions, and mitigate algorithmic bias from highly connected residues.

**Figure 2.**
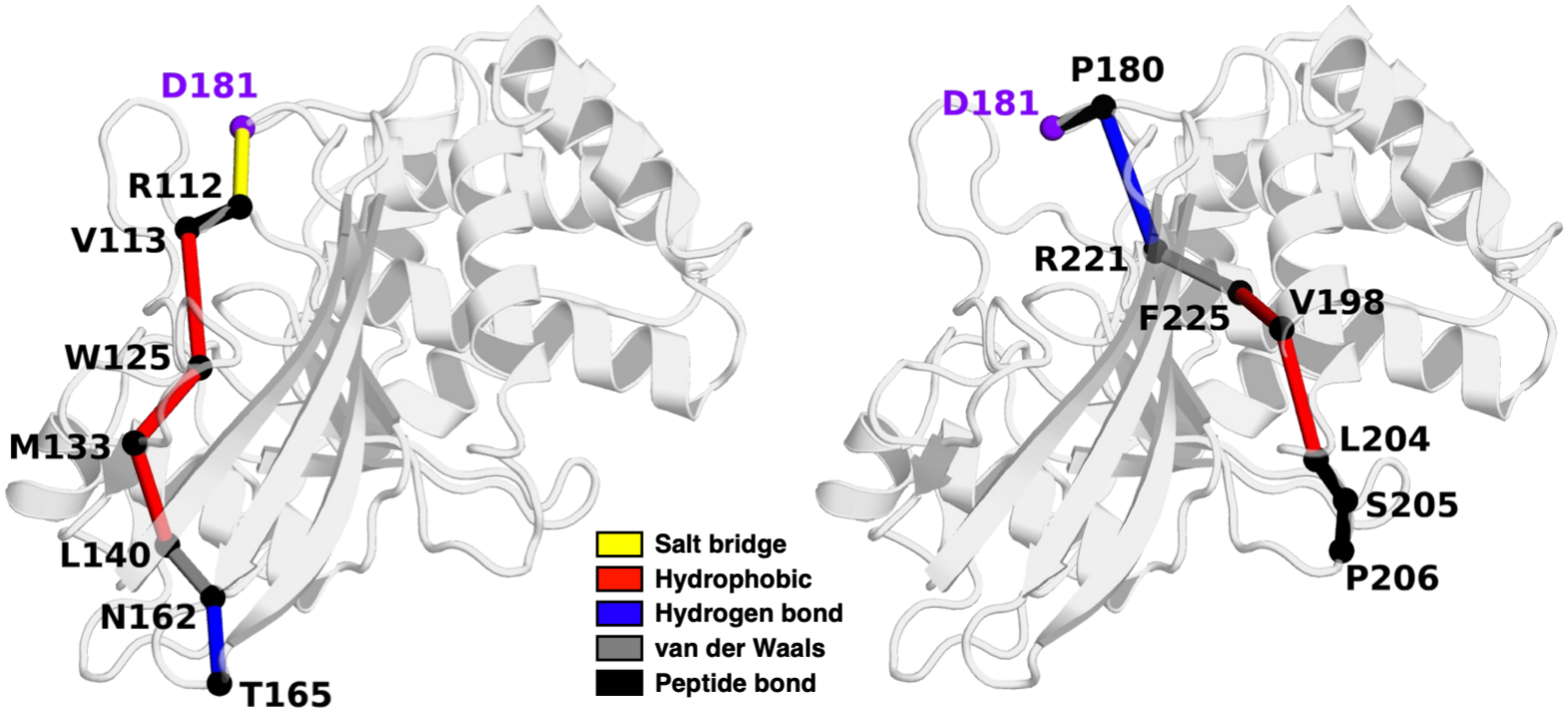
Illustration of the shortest communication pathways that connect distal residues T165 (left) and P206 (right) to the catalytically important general acid D181 in protein tyrosine phosphatase 1B (PTP1B). Pathways were calculated using ProteinPathNetwork (PPN) based on analysis of an exemplar 1.5 μs simulation trajectory of this system from our prior work (68). These pathways involve a combination of non-covalent interactions and peptide bonded residues. Specifically, PPN uses a distance-weighted, sink-normalized betweenness centrality formulation (Eq. 1), paired with a randomized null model, to identify statistically significant pathways, rank residues based on their involvement in these pathways, and classify residues as pathway bottlenecks or high-degree structural hubs.

PPN constructs a standard protein graph in which all residues are identified as nodes, and all covalent or non-covalent interactions are identified as edges. The length of these edges is then either set proportionally to the occupancy of the interaction (simplest method) or is scaled by residue-residue correlation or mutual information. Shortest paths are then calculated between a given user-provided source (ideally a residue of known importance) and all other residues, with distance-dependent weighting of the sinks, in order to capture distal communication across the scaffold. Node betweenness is then scored by:

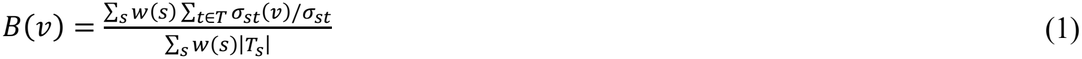

where *w*(*s*) is the weighting of the sinks, 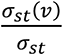 is the fraction of shortest paths that travel through *v*, and |*T_s_*| is the number of sinks reachable from the source, *s*. This method is based upon betweenness centrality as defined by Brandes (69), expanded to include distance weighting to favor paths involving residues that are distal to the region of primary interest (for instance the active site), along with normalization by the total number of sinks reachable by *s*.

The advantage of shortest-path betweenness centrality analysis on a RIN is that it can provide insight into which residues are important for communication across the scaffold; however, such analysis can also be skewed by internal residues which are so well-connected among residues in the core of the protein that any path across the structure would likely involve them. While these residues are central to the graph, they would not be ideal locations for mutagenesis, as modifications at such positions would likely destabilize the protein fold. To mitigate this, the procedure above is repeated for a number of random sites, and a *z*-score and *p*-value are computed to describe how likely that score is, based on a random selection of sites.

Finally, nodes are scored by the betweenness metric defined in Eq. 1, and their node degree (the number of interactions formed by each residue). Based on this, each node can then be classified as a “hub” or “bottleneck”, following ref. (70). In this framework, “hubs” are residues connected to many other nodes, while “bottlenecks” connect clusters of connections. PPN defines hubs by having a node degree of above 20% (user-tunable, based on filtering for only non-covalent interactions), and bottlenecks as having non-zero betweenness values, but a *p*-value < 0.05.

PPN uniquely allows for the distinction among highly interconnected residues (hubs), residues which are always located on the shortest paths between two distal residues (high betweenness but not a bottleneck), and residues which are uniquely bottlenecks for a given set of sink residues (bottleneck). PPN builds on and extends beyond related methods such as the Shortest Path Map (SPM) approach (63) by combining distance-weighted, sink-normalized betweenness centrality (benchmarked against a randomized null model), together with node degree, to classify each residue as either a hub or as a pathway bottleneck. This allows PPN to identify not only residues that are generally important for allosteric communication across the scaffold, but also residues that are uniquely important for allosteric communication involving a particular residue subset.

## Showcase Applications

### Showcase Application 1: Using KINSHIP to Characterize Protein-Nucleic Acid Interactions

A major expansion of KINSHIP compared to KIF (52) and KIN (32) is the ability to now consider not only intra-protein but also protein-nucleic acid interactions. In prior work, we performed detailed analysis of the transcription factors MarA and Rob, to understand how they discriminate between different DNA sequences (71). MarA and Rob are homologous members of the AraC/XylS family of proteins (72), that each regulate multiple genes (“regulons” (73)) involved in resistance to antibiotics, organic solvents, heavy metals, and oxidative stress (74). Inhibition of MarA and Rob is thus of interest in the race to develop new treatments to fight multidrug resistant bacteria (72; 75-78). An important step in this direction is to obtain an intimate understanding of dynamic transcription factor-DNA interactions, and how they can be altered to prevent DNA binding (for instance, in recent work, we showed how this could be achieved by targeting the N-terminal dynamics of MarA (78)).

Structurally, MarA and Rob share a ∼100 amino acid DNA binding domain (79; 80), with Rob carrying an additional ∼180 amino acid C-terminal domain that is likely involved in effector binding (80) (see **Figures 3A** and **B**). As with many DNA-binding proteins (81; 82), both MarA and Rob contain two helix-turn-helix (HTH) motifs, that interact with “A-box” and “B-box” regions on their respective promoters (79; 80). Despite the high sequence similarities of their DNA binding domains (71% (80)), the two transcription factors interact with DNA through different binding modes (79; 80) (**Figure 3**): MarA bends DNA upward by 35° allowing it to interact with both A- and B-boxes of the promoter simultaneously (79), while Rob interacts with the DNA only at the A-box through its N-terminal HTH motif, with the C-terminal HTH helix sitting on the surface of unbent DNA (80), likely due to an acidic C-terminal loop that prevents DNA bending through a steric clash (80). The Rob C-terminal domain, in turn, has been suggested to be important for both facilitating a “sequestration-dispersal” mechanism that controls Rob’s ability to interact with the transcription machinery, coupled with protection of the Rob N-terminal domain from degradation by Lon protease (83).

**Figure 3.**
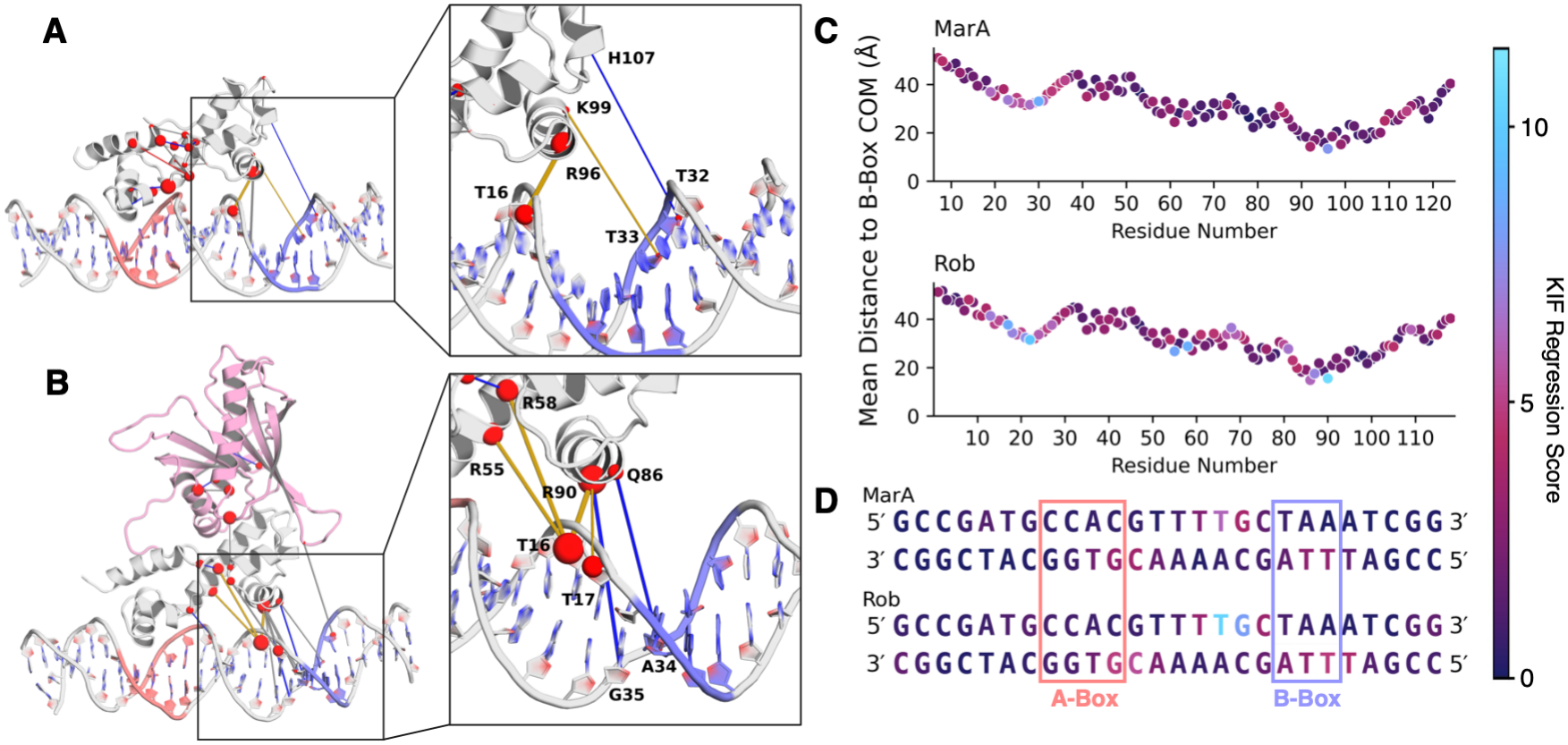
Structural comparison of MarA and Rob, and corresponding KINSHIP analysis. (**A**, **B**) Projection of important residues and residue importance for the (**A)** MarA and (**B**) Rob complexes with *mar*. The top 20 important residues are shown as spheres scaled by residue scores, and individual interactions are shown in gold (salt bridges), blue (hydrogen bonds) and gray (van der Waals interactions). Insets omit van der Waals interactions for clarity. The A-box and B-box are colored as in panel (**D**). The additional C-terminal domain in Rob is projected in pink, while the conserved DNA-binding motif is shown in gray. (**C**) Key Interactions Finder (KIF) (52) regression score for MarA/Rob protein residues interacting with the *mar* promoter. (**D**) KIF regression score for *mar* DNA nucleotides interacting with either MarA or Rob, with A-box and B-box highlighted. The key interactions for capturing C-terminal helix-turn-helix (HTH)-motif interactions with the *mar* promoter B-box (based on the centers of mass between the two) were extracted from 3 x 2.5 μs molecular dynamics simulations of each transcription factor/DNA complex, with simulations subsampled every 60 simulation frames (frames were saved every 10ps of simulation time), extracted from MD simulations performed in ref. (71).

Here, we use the our prior molecular dynamics (MD) simulations (3 x 2.5 μs simulations per system, 15 μs cumulative simulation time) of MarA and Rob in complex with the *mar* promoter (71) as a model system to showcase KINSHIP’s extension from KIF (52) and KIN (32) to include nucleic acid functionality **(Figure 3**). While Rob preferentially binds the *micF* promoter, the difference in binding affinity towards *mar* and *micF* is minimal (80), and using a common promoter allows streamlining of KINSHIP analysis.

As our starting point, we computed the distances between the center of mass of the B-box and the HTH-motif binding helix across these trajectories, using the resulting distances (**Figure S1**) as features to create a KIFNetwork, leveraging the RegressionAnalyzer (**Figure 1**). In doing so, we obtain a ranking of residues and interactions which are identified as key to predicting this distance (**Tables S1** and **S2**). Our data indicate that the Rob structure contains more highly scoring residues than the MarA structure (**Figure 3**), likely due to the higher fluctuations in B-box distances observed within this structure, and therefore more transient interactions playing key roles in this transition (71). This aligns well with the observation that most of the high-scoring interactions in Rob involve interfacial residues, while many of the high-scoring interactions in MarA involve distal protein-protein interactions (**Figure 3).** However, even the residues which do not notably differ in their average B-box distances between MarA and Rob also score higher in Rob than MarA, indicating coupled conformational fluctuations across the Rob scaffold, impacting the B-box interactions. In particular, R96 is shown as having a high score for both transcription factors, aligning with prior results highlighting the importance of this residue to mediating DNA binding in the B-box of target promoters (71; 79; 80; 84), although, given its position relative to the DNA, its score is surprisingly higher for Rob than for MarA (**Figure 3** and **Tables S1** and **S2**). Specifically, R96 (MarA numbering) penetrates into the DNA major groove, contributes to the 35° upward motion of the DNA (79). In contrast, as the DNA remains linear in Rob, the R90 (Rob numbering) DNA interactions are transient, and primarily with the phosphate backbone (80; 84).

Interestingly, in the MarA structure, we see a high score associated with H107 residue, which was not previously identified as an important residue in mediating this interaction. Considering that this residue is not found in the Rob sequence and also is partially blocked from interacting with the B-box due to the 187-193 acidic loop in Rob, it is likely that this residue is important in differentiating the quality of interactions between MarA and Rob. In particular, we note that this residue can only form a hydrogen bond with the *mar* DNA after the 35° upward motion DNA turn (**Figure S2)**. We also note that even though the C-terminal acidic loop (residues 187-193) can come fairly close to the B-box, the regression scores for these residues remain generally quite low (**Figure S3**), suggesting that prior observations that this loop can prevent strong C-terminal HTH helix binding in the B-box for Rob (71; 80) are rather primarily due to steric/electrostatic interference from this loop. Thus, KINSHIP observations agree well with prior experimental and computational observables (71; 79; 80; 84), validating the reliability of our approach.

We additionally calculated the correlation between individual contacts and the center-of-mass distance between the HTH-motif and the B-box, using the NumPy (85) “corrcoef” function (**Figure S4**). Specifically, the correlation is computed between the interaction scores and the target value (the distance in this case). Based on this analysis, the strongest negatively correlated contact in both systems is the HTH2 Arginine (R96 in MarA and R90 in Rob) interacting with nucleotide C18 of the *mar* promoter (numbering follows our prior work (71)). This interaction forms when the HTH2 helix makes contact with the B-box. In Rob, R90 additionally interacts with the T16 and G17 backbones, strengthening the overall interaction score of the R90 residue. MarA’s weaker coupling with DNA is reflected in the Pearson correlation (*r*) values, showing a maximum *|r|* of 0.53 against that of 0.78 in Rob. It was also observed that S26 in MarA, which forms part of a loop on the HTH1 subdomain, makes contact with Y86 and G87 in the HTH2 recognition helix. This points to stabilizing inter-subdomain interactions that occur in MarA, corresponding with the findings in ref. (78). L24 is another highly anti-correlated residue in MarA, suggesting its involvement in mediating protein-protein contacts that facilitate the binding of MarA to the *mar* promoter B-box. Mutagenesis studies suggest that L24 is critical to MarA activity, with the L24A variant showing less than 20% activity relative to wild-type MarA (86). Overall, this analysis demonstrates that KINSHIP can be used to successfully identify both local interfacial contacts and distal residues coupled to continuous conformational variables in protein-nucleic acid complexes.

### Showcase Example 2: Mapping Allosteric Residues Using Interaction Path Analysis

To showcase the performance of ProteinPathNetwork (PPN), we test this approach on the well-studied third PDZ protein (PDZ3) of post-synaptic density protein-95 (PSD-95, **Figure 4**), a ∼100 amino acid protein domain that is a classical benchmark system for studies of protein allostery (see *e.g.*, refs. (52; 87-96), among others). We previously validated the performance of KIF (52) on predicting perturbed residues in PDZ3 upon formation of a complex with the CRIPT peptide (97), which is known to allosterically modulate this domain (92; 98; 99). We will showcase here how PPN can be used both in isolation and in tandem to methods such as KIF to determine key allosteric residues in proteins.

**Figure 4.**
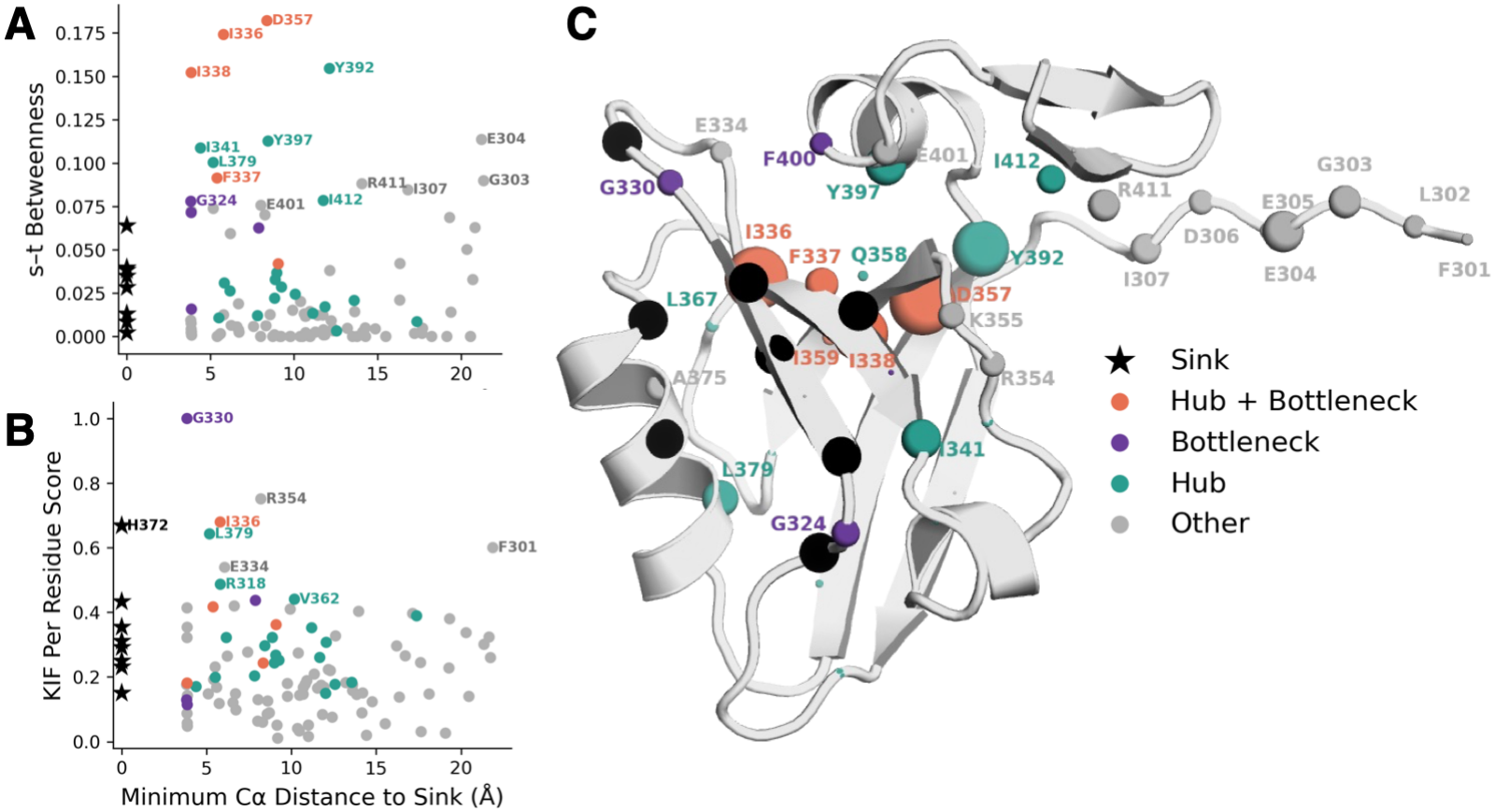
Allosteric pathway mapping using KINSHIP. (**A**) Minimum Cα-atom distance between the PDZ3 domain and the CRIPT peptide (97), plotted *vs.* the ProteinPathNetwork (PPN) source-target (*s*-*t*) betweenness score. (**B**) Minimum Cα-atom distance between the PDZ3 domain and the CRIPT peptide (97), plotted *vs.* the KIF score (52), using the peptide-bound and unliganded structures as target and reference states, respectively. For (**A**) and (**B**), only top-scoring residues are labeled for clarity; further details are provided in **Table S3**. (**C**) Projection of PPN residues classified by type, annotations are shown for residues with non-negligible betweenness scores. Spheres scaled by betweenness score. All results collected from the final 100 ns of 10 x 200ns molecular dynamics simulations of PDZ3 in both the unliganded and peptide-bound states, from our prior work (52). Throughout, sinks were chosen as peptide-interacting residues.

In prior work, we performed 10 x 200ns MD simulations of PDZ3 in both its unliganded and peptide-bound forms (52). We use here the last 100 ns of each of those trajectories to compute a ProteinPathNetwork using mutual information to weight the length of the graph edges and then identify hubs and bottlenecks across the scaffold (**Figure 4** and **Table S3**). We additionally computed a KIFNetwork based on classification of unliganded or peptide-bound state. KIF scores (52) can be used in tandem with ProteinPathNetwork to better understand the system of interest by distinguishing residues driving conformational or state transitions, which can then be classified as hubs or bottlenecks within the system by ProteinPathNetwork. A comprehensive demonstration of PPN versus KIF scores and an alternate allosteric path calculation method, Shortest Path Map (SPM) (63), is shown in **Table S3.** We note that none of these methods individually capture all residues on the PDZ3 scaffold which contribute to peptide binding, but that PPN successfully captures residues that are not identified by either KIF or SPM, motivating its use in further studies. A more detailed analysis of positions of interest is described further below.

Our original KIF analysis (52) demonstrated that peptide binding altered the dynamics of the *β*2-*β*3 loop, as well as residues on the α2-binding helix and α3-allosteric helix, all of which are known to be important to PDZ3 allostery (87; 98; 100). Our PPN analysis (**Figure 4**) takes this further by providing mechanistic classification of the allosteric nodes rather than treating all high-scoring residues equally. Specifically, PPN correctly identifies multiple important residues (92), including G330 and F400 as bottlenecks, and L379, A347, R312, Y397, and L367 as hubs. Further, I336 and D357 are identified as both hubs and bottlenecks.

Importantly, despite having a modest KIF score, PPN analysis flags D357 as having the highest source-target betweenness score (**Figures 4A** and **B**). Structurally, D357 is a partially buried residue, that sits on the tip of α1-β4 turn. A study of the pH-driven polymorphic behavior of the PDZ3 domain identified this residue, which participates in a salt-bridge with R312, as having the biggest differences in p*K*_a_ value (∼1.3 units) across polymorphs (101). When the p*K*_a_ of this Asp is perturbed, R312 takes on a different rotamer interacting instead with a nearby glutamic acid side chain, and it was argued that this perturbation results in the displacement of the α1-helix, which dynamically transmits through to the canonical binding site (101). This residue has similarly been implicated to be part of a “hidden allosteric network” which drives dynamic allostery in PDZ3 through rewiring of electrostatic interactions (102). The centrality of this side chain has been also flagged in prior analysis of mechanical couplings between the protein backbone and sidechains (103), as well as collective sidechain dynamics driving entropic contributions to dynamic allostery in PDZ3 (104).

Conversely, the off-binding site residue G330, which is located on a mobile loop, has been identified as an important allosteric residue and a crucial residue for determining PDZ3 ligand preference (105). This residue has the highest KIF score and is identified as a bottleneck (**Figures 4A** and **B**). These two examples showcase the fact that KIF and PPN analyses, which characterize local perturbation/state discrimination and global path centrality/bottlenecks provide complementary information. In tandem, these approaches can facilitate rational protein design by identifying residues important in differentiating two states and then understanding how those residues interact with the rest of the protein scaffold, providing a better description of allosteric networks, as well as guiding enzyme design campaigns by potentially more reliably choosing appropriate residues to mutate for an intended catalytic purpose.

### Showcase Example 3: Tracking Water Networks to Probe Cysteine Oxidation

Protein tyrosine phosphatases (PTPs) are crucial regulatory enzymes, playing important roles in cellular signaling (106), as a result of which many PTPs are important anti-cancer drug targets (107–111). These enzymes contain a characteristic phosphate binding P-loop motif ((H/V)CX_5_R(S/T)) that is typically rigid and structurally conserved (112–117). However, and atypically, many archaeal PTPs carry mobile P-loops, that undergo conformational transitions between active and inactive conformations (118–120) (**Figure 5**). Our group has previously engineered a chimeric archaeal PTP, “ShufPTP”, with a host of unusual biophysical and biochemical properties, including mechanistic backups, high P-loop flexibility, and an extremely high melting temperature of >130 °C (120). Further, many PTPs are oxidatively regulated at their active site cysteine nucleophile (120–123), and hydrogen peroxide has been identified as a specific inactivator for these enzymes (*e.g*., refs. (124–130), among others). ShufPTP, however, undergoes exceptionally facile oxidation, with a *k*_inact_ of 65 ± 5 M^-1^ s^-1^, higher than that previously reported for any PTP (120, 124).

**Figure 5.**
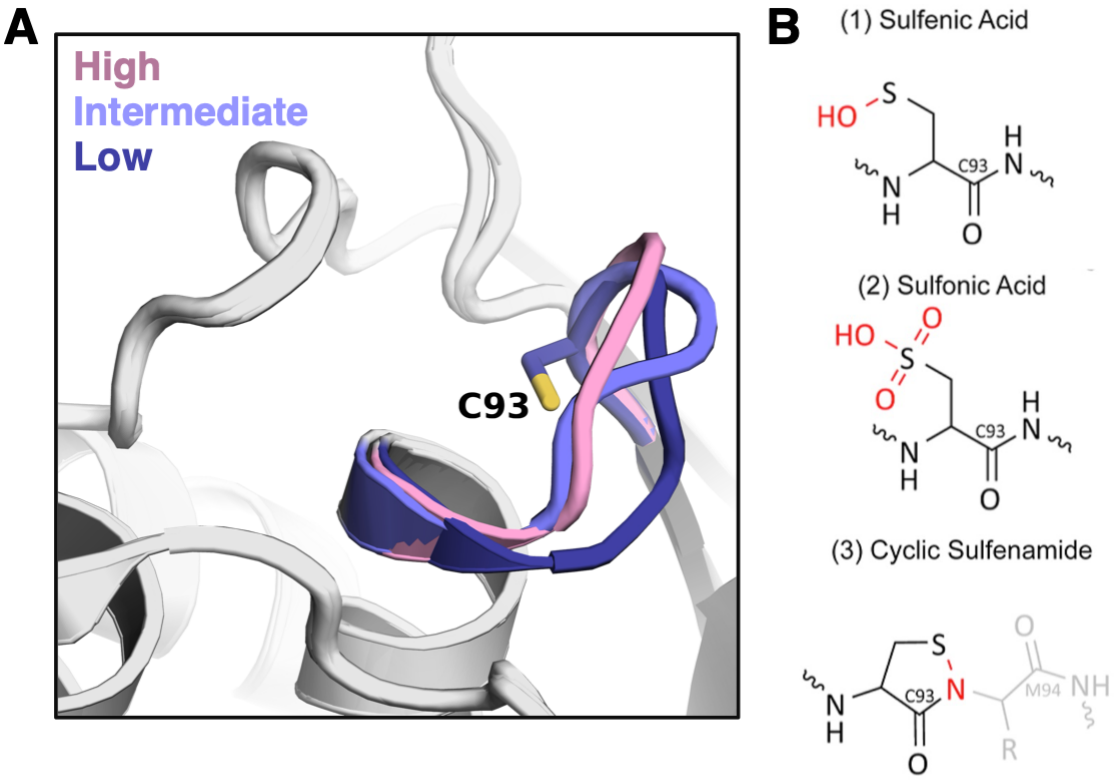
**(A)** High (pink), intermediate (blue), and low (dark blue, catalytically active) states of the engineered archaeal PTP ShufPTP P-loop (PDB IDs: 9E9U, 9E9M, and 9E9N, respectively, see ref. (120)). (**B**) Representation of observed oxidation states of the catalytic cysteine (120). Panel (**B)** is reproduced from ref (120). Copyright 2026 American Chemical Society. Available under a CC-BY license. Copyright 2026 D. Yehorova, N. Alansson, R. Shen, J. M. Denson, M. Robinson, V. A. Risso, N. Ramirez Molina, J. P. Loria, E. A. Gaucher, J. M. Sanchez-Ruiz, A. C. Hengge, S. J. Johnson, S. C. L. Kamerlin.

It has been suggested that the facile oxidation cysteine oxidation observed in ShufPTP is due to a combination of P-loop mobility, and increased solvent accessibility of the active site compared to other PTPs (131), which would increase the availability of deprotonated thiolate (S-) forms of the cysteine, as well as stabilizing higher oxidation states of the cysteine nucleophile (131; 132). Supporting this, structures have been solved of ShufPTP with this cysteine in its sulfenic acid, sulfonic acid, and cyclic sulfenamide forms (**Figure 5**, see PDB IDs: 9E9U, 9E9L, 9E9M and 9E9N) (120). Tracking such water networks is an ideal problem for the WatCon module of KINSHIP. Here, we compare active site networks in ShufPTP and the canonical protein tyrosine phosphatase 1B (PTP1B, *k*_inact_ of 18.5 ± 1.6 M^-1^ s^-1^) based analysis of our prior MD simulations of both enzymes (5 x 500 ns per system) (120), to showcase differences in water network structures and active site solvation in the two systems.

Based on comparison of water networks between PTP1B and ShufPTP, we observe a higher density of water clusters sites in ShufPTP *vs.* PTP1B, coupled with correspondingly higher per-residue water interaction scores in ShufPTP (**Figure 6** and **S5**). This indicates greater solvation of the ShufPTP active site compared to PTP1B, as was previously suggested (120). More importantly, our WatCon analysis now reveals the formation of higher occupancy water clusters near the catalytic cysteine of ShufPTP than in PTP1B, where water molecules prefer to form clusters in the region between decorating catalytic loops (the catalytic acid-loop and adjacent E-loop). This is consistent with prior analysis of all proteins containing oxidized cysteines in the Protein Data Bank (133) as of March 2021, which found that crystallographic waters are more likely to be found in close proximity to cysteine side chains in their sulfenic or sulfonic acid forms (131).

**Figure 6.**
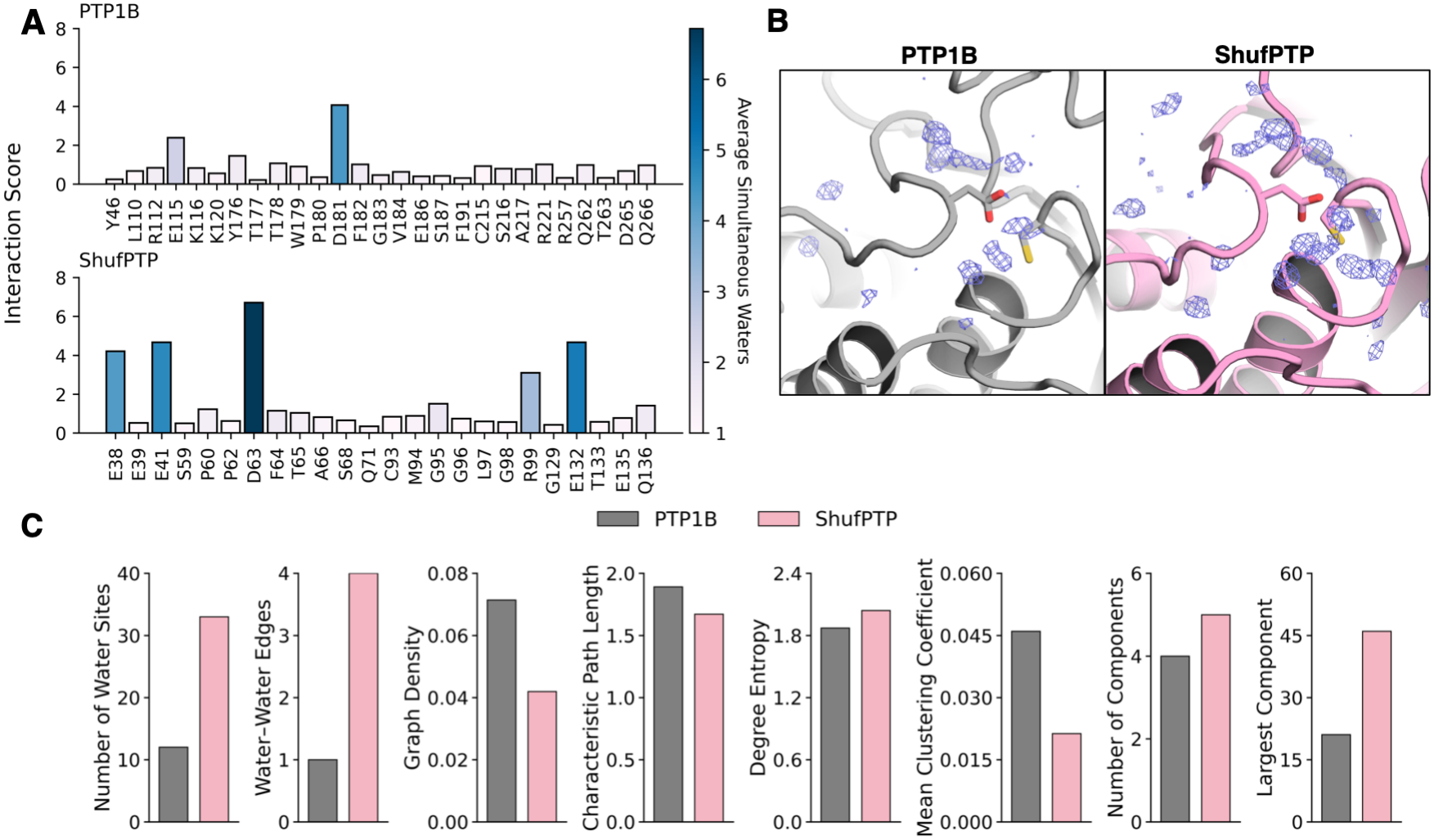
(**A**) PTP1B and ShufPTP residues classified by WatCon (37) interaction score and average simultaneous interacting waters per residue. (**B**) Projected water density sites shown at *σ* = 3.0. (**C**) Graph centrality metrics calculated for water network graphs for PTP1B and ShufPTP. All data collected from 5 x 500 ns simulations of PTP1B and ShufPTP in the unliganded, closed acid loop, open P-loop conformations. WatConNetworks were created using a 10Å active region centered on the conserved P-loop R221 residue (PTP1B numbering).

Further, PTP-mediated catalysis is facilitated by the involvement of a conserved aspartic acid side chain on the decorating acid loop, as well as a conserved arginine on the phosphate binding P-loop (located at the C-terminal end of the loop) (106). In our analysis (**Figure 6** and **S5**), both residues have notably higher interaction scores in ShufPTP (D63, R99) than PTP1B (D181, R221). We can leverage graph-theory based calculated metrics to further pinpoint differences in how solvation differences in PTP1B and ShufPTP could lead to differences in behavior. For instance, outside of a logical increase in the number of water-water edges and water sites in ShufPTP, we notice a decrease in graph density overall in ShufPTP, along with a slight decrease in characteristic path length and a slight increase in degree entropy (**Figure 6**). These results imply that not only are there more water molecules found within the ShufPTP active site compared to PTP1B, but that the presence of these extra water molecules result in a less tightly coordinated active site, and therefore more potential for cysteine oxidation and disruption of P-loop structure. Overall, our analysis showcases the effectiveness of the WatConNetwork of KINSHIP in extracting valuable biochemical insights into protein function, and provides a molecular rationale for why the ShufPTP cysteine nucleophile is so readily amenable to oxidation (120).

## Discussion

We present here KINSHIP, a unified modular framework for comprehensive analysis of residue and water interaction networks in proteins and other macromolecules, as well as the evolutionary dynamics of such networks. KINSHIP builds on prior tools developed within our group (KIF (52), KIN (32) and WatCon (37)), while expanding functionality to include “ProteinPathNetworks”, a graph-based distance weighted shortest-path centrality algorithm (paired with a randomized null model) to characterize long-range allosteric pathways in proteins, as well as expanding to include nucleic acid and ligand support both natively and by interfacing with AP-Net (59). We demonstrate the application of KINSHIP to three showcase applications: (1) characterizing protein-nucleic acid interactions in the transcription factors MarA and Rob (72), (2) characterizing long-range allostery in the PDZ3 domain upon formation of a complex with the CRIPT peptide (93), and (3) dissecting the role of water networks in nucleophilic cysteine oxidation in an engineered chimeric protein tyrosine phosphatase, ShufPTP (120). Together, these showcases demonstrate that KINSHIP is a versatile and integrated platform for gaining novel biochemical insight into how interaction networks drive protein function.

## Supporting Information

Additional examples of KINSHIP analysis are provided as Supporting Information.

## Acknowledgements

S.C.L.K. was supported by the National Institute of General Medical Sciences (NIGMS) of the National Institutes of Health under award number 1R35GM161177. P.M.K. was supported by NIH R01GM132319. This research was made possible in part by the investment and involvement of the Georgia Research Alliance. S.C.L.K. is the Georgia Research Alliance -Vasser Woolley Chair of Molecular Design at the Georgia Institute of Technology.

## Data Availability Statement

KINSHIP is available on https://github.com/kamerlinlab/KINSHIP, under version 3 of the Gnu Lesser Public General License (GPLv3). KINSHIP documentation is available at https://kamerlinlab.github.io/KINSHIP/.

## AI Disclosure Statement

During the preparation of this work, the authors used Claude Opus 5.5 along with Gemini Pro 3.0 and Hydrogen, with human oversight, to enhance background research, support human-driven data analysis, improve the clarity of the text, and check for any inconsistencies. Code development was assisted substantially by Claude Opus 5.5, with architecture, oversight, and verification provided by the authors. All data, figures and scientific conclusions are generated by the authors, all AI use was performed with human oversight and validation, and the authors take responsibility for all contents of the manuscript.

