## Supporting Information for "Key Interaction Networks for Structural and Hydration Influences in Proteins (KINSHIP): A Unified Graph-Theory Analysis Framework"

[1] School of Chemistry and Biochemistry, Georgia Institute of Technology, 901 Atlantic Drive NW, Atlanta, GA 30332, USA. [2] School of Biological Sciences, Georgia Institute of Technology, 950 Atlantic Drive NW, Atlanta, GA 30332, USA. [3] The Wallace H. Coulter Department of Biomedical Engineering, Georgia Institute of Technology, 313 Ferst Drive, Atlanta, GA 30332, USA. [4] Department of Cell and Molecular Biology, BMC Box 576, S-75124 Uppsala, Sweden. [5] Department of Chemistry, Lund University, Box 124, 22100 Lund, Sweden. [6] School of Chemical and Biomolecular Engineering, Georgia Institute of Technology, 311 Ferst Dr., Atlanta GA 30332, USA

Corresponding author email address: skamerlin3@gatech.edu

### Table of Contents

Supplementary Figures ........ S3

Supplementary Tables ........ S8

Supplementary References ........ S16

### Supplementary Figures

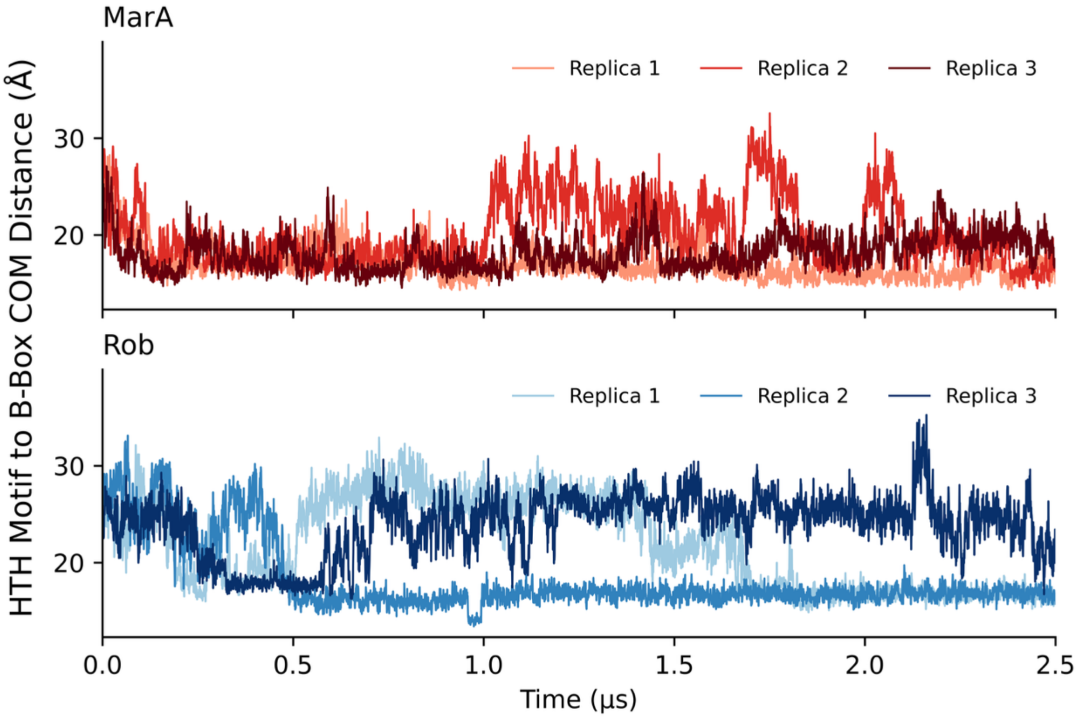

**Figure S1. Time evolution of the C-terminal helix-turn-helix (HTH)-motif interactions with the *mar* promoter B-box.** Based on the distance between centers of mass between the HTH motif and the B-box, during 3 x 2.5 μs molecular dynamics simulations of each transcription factor/DNA complex, based on MD simulations performed in ref. (1).

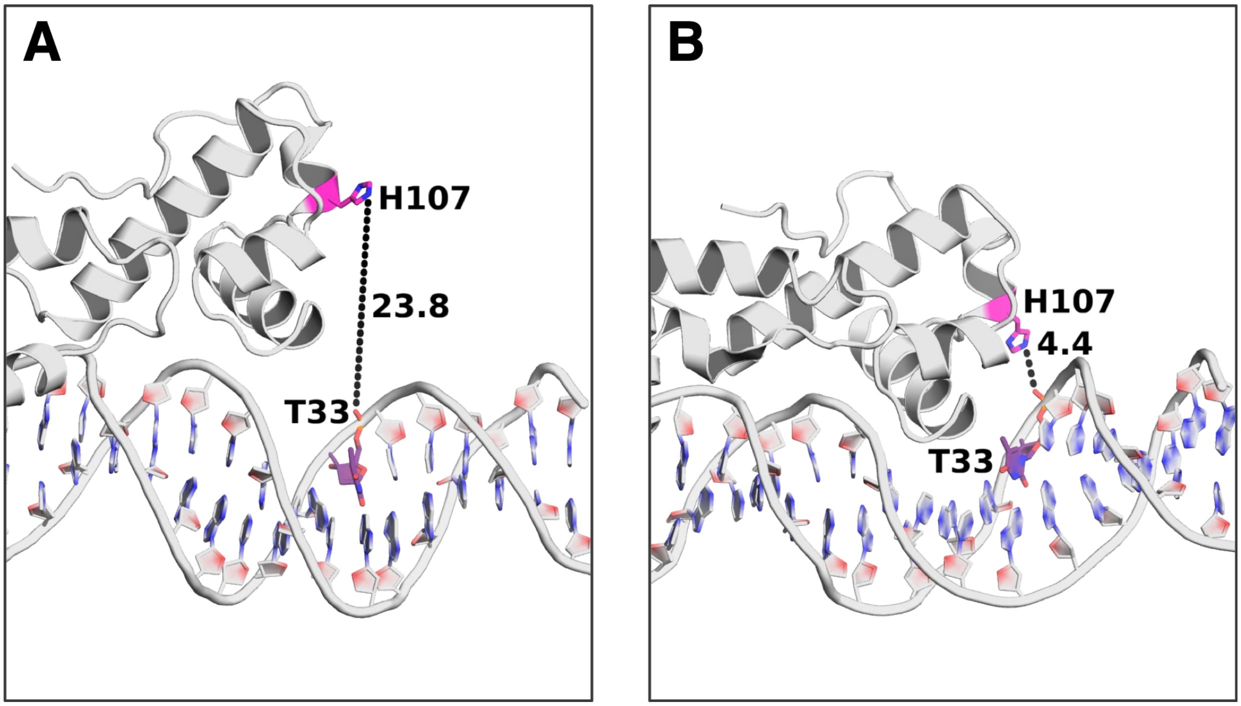

**Figure S2. Visualization of the H107-DNA interaction suggested by KINSHIP to be involved in regulating the distance between the helix-turn-helix (HTH)-motif and B-box distances in MarA**. (**A**) H107 is very far from the DNA interface when the DNA is linear, but (**B**) is able to form an interaction with T151 as the DNA bends upwards. Overall average distance is $9.8 \pm 4.0$ Å (std).

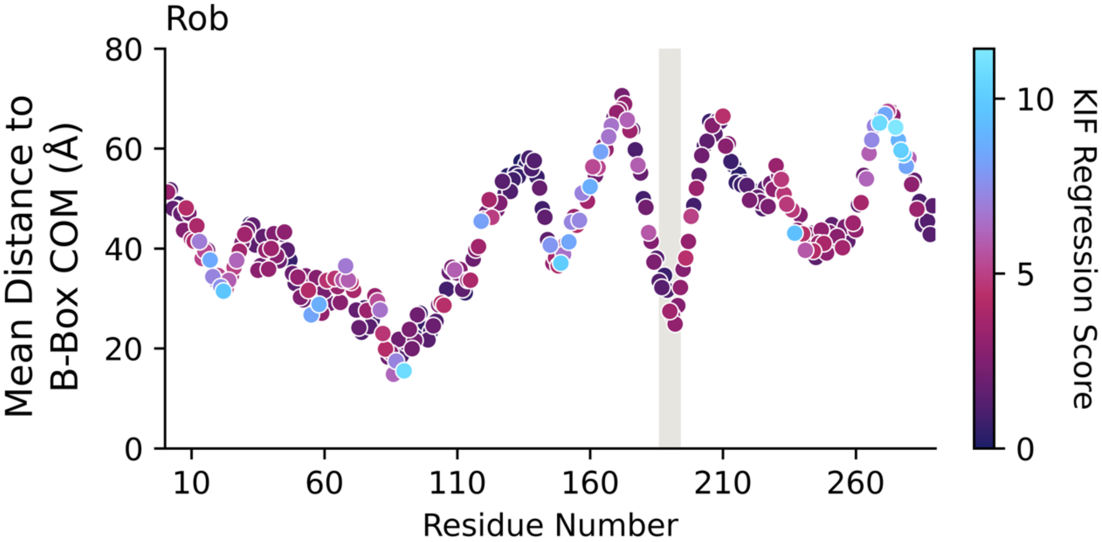

**Figure S3. KIF (2) regression score for Rob protein residues interacting with the *mar* promoter**. Shaded region indicates the Rob C-terminal acidic loop (residues 187-193).

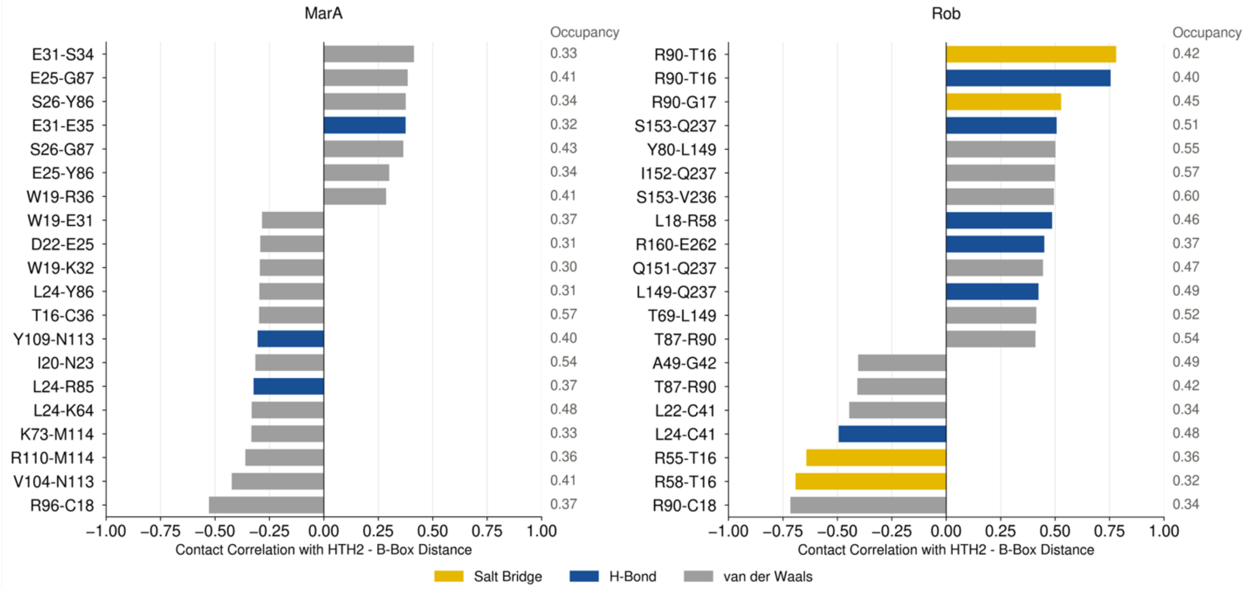

**Figure S4. Top 20 contacts correlated with the helix-turn-helix (HTH)-motif – B-box center of mass distance in MarA and Rob.** Correlations among contact interactions and HTH-B-box distance, as calculated using the KIF module of KINSHIP, were calculated using the NumPy (3) “corrcoef” function. A minimum occupancy filter of 0.3 (30% of frames) was applied. Bars are colored by interaction type (see legend). For further details on the specific interaction types, see **Tables S1** and **S2**.

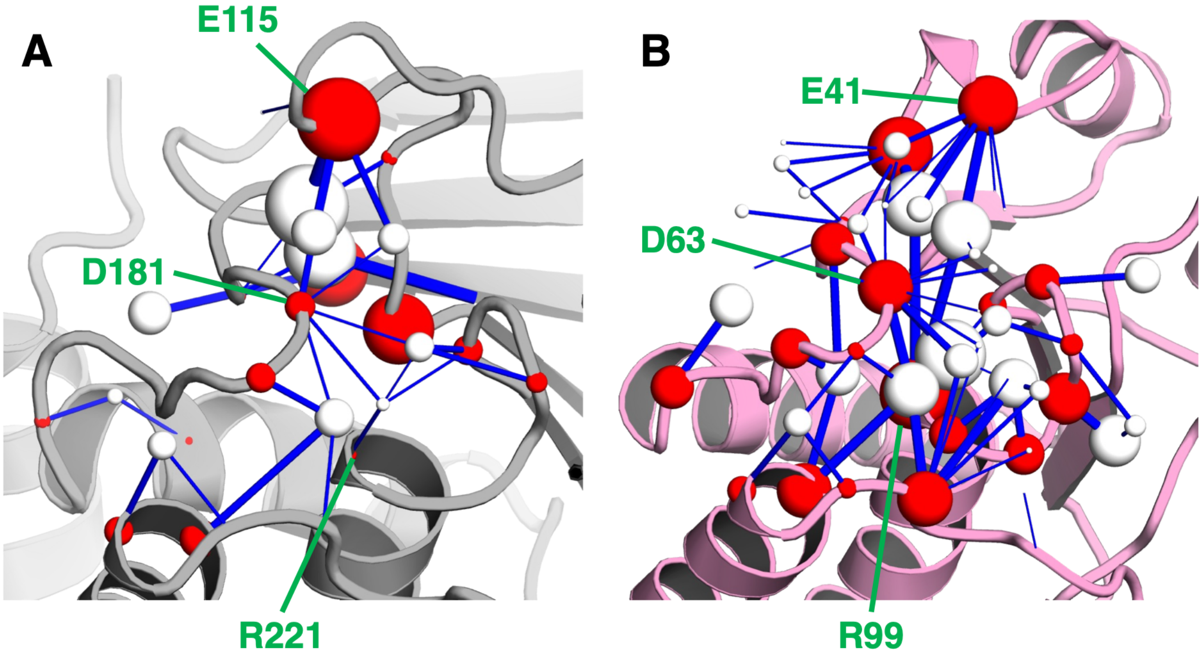

**Figure S5. Projected water cluster sites for each of (A) PTP1B and (B) ShufPTP**. Water interactions shown as blue lines. Spheres and interactions scaled by percent water interaction occupancy across trajectory frames. E115, D181, and R221 (PTP1B numbering) annotated for common reference.

### Supplementary Tables

**Table S1.** Ranking of the top 20 interactions between MarA and the *mar* promoter calculated using the KIF module of KINSHIP.[a]

| Rank | Resid 1 | Resid 2 | Interaction Type | KIF Score | Occupancy |
| --- | --- | --- | --- | --- | --- |
| 1 | R96 (sc) | T16 (bb) | Salt Bridge, H-bond | 0.7981 | 0.4293 |
| 2 | R96 (sc) | C18 (bs) | van der Waals | 0.5262 | 0.3674 |
| 3 | S26 (mc) | K64 (sc) | H-bond | 0.4315 | 0.2161 |
| 4 | L30 (mc) | S34 (mc) | H-bond | 0.4177 | 0.2586 |
| 5 | E25 (mc) | G87 (mc) | van der Waals | 0.4057 | 0.4307 |
| 6 | V104 (sc) | N113 (sc) | van der Waals | 0.4057 | 0.4152 |
| 7 | N23 (mc) | S26 (sc) | H-bond | 0.4002 | 0.1974 |
| 8 | E25 (mc) | E84 (mc) | van der Waals | 0.3973 | 0.1501 |
| 9 | E31 (mc) | S34 (wc) | van der Waals | 0.3968 | 0.3438 |
| 10 | K99 (sc) | T33 (bb) | Salt Bridge, H-bond | 0.3966 | 0.2618 |
| 11 | N23 (wc) | L28 (sc) | van der Waals | 0.3968 | 0.3438 |
| 12 | E31 (mc) | E35 (mc) | H-bond | 0.3943 | 0.3246 |
| 13 | W19 (sc) | L28 (sc) | Hydrophobic | 0.3866 | 0.2618 |
| 14 | P27 (wc) | G87 (mc) | van der Waals | 0.3964 | 0.1996 |
| 15 | P27 (mc) | K64 (sc) | van der Waals | 0.3834 | 0.2210 |
| 16 | L24 (wc) | K64 (sc) | van der Waals | 0.3823 | 0.1392 |
| 17 | D22 (mc) | E25 (sc) | van der Waals | 0.3787 | 0.2105 |
| 18 | S26 (mc) | G87 (mc) | van der Waals | 0.3770 | 0.4284 |
| 19 | H107 (sc) | T32 (bb) | H-bond | 0.3744 | 0.2334 |
| 20 | L28 (sc) | I60 (sc) | Hydrophobic | 0.3645 | 0.1553 |

[a] For multiple interaction types, the highest score is shown for clarity. The following abbreviations are used: sc (side-chain), mc (main-chain), wc (whole-chain for vdW only), bb (nucleic acid backbone), and bs (base).

**Table S2.** Ranking of the top 20 interactions between Rob and the *mar* promoter calculated using the KIF module of KINSHIP.[a]

| Rank | Resid 1 | Resid 2 | Interaction Type | KIF Score | Occupancy |
| --- | --- | --- | --- | --- | --- |
| 1 | R90 (sc) | T16 (bb) | Salt Bridge, H-bond | 0.7981 | 0.4293 |
| 2 | R90 (sc) | C18 (bs) | van der Waals | 0.7112 | 0.3383 |
| 3 | R58 (sc) | T16 (bb) | Salt Bridge, H-bond | 0.6877 | 0.3184 |
| 4 | R55 (sc) | T16 (bb) | Salt Bridge, H-bond | 0.6442 | 0.3536 |
| 5 | R90 (sc) | G35 (bs) | H-bond | 0.6405 | 0.2942 |
| 6 | R90 (sc) | G17 (bs) | van der Waals | 0.6179 | 0.2892 |
| 7 | Q86 (sc) | A34 (bs) | H-bond | 0.5880 | 0.2656 |
| 8 | R81 (mc) | G17 (bb) | van der Waals | 0.5848 | 0.2512 |
| 9 | R90 (sc) | C36 (bs) | van der Waals | 0.5724 | 0.2346 |
| 10 | D192 (sc) | T32 (bb) | van der Waals | 0.5694 | 0.2390 |
| 11 | R90 (sc) | C36 (bs) | van der Waals | 0.5621 | 0.2476 |
| 12 | T87 (sc) | G17 (bs) | van der Waals | 0.5204 | 0.2205 |
| 13 | R90 (sc) | G17 (bb) | Salt Bridge, H-bond | 0.5046 | 0.4363 |
| 14 | S153 (mc) | Q237 (sc) | H-bond | 0.4999 | 0.5005 |
| 15 | Q86 (sc) | T33 (bs) | van der Waals | 0.4988 | 0.1977 |
| 16 | I152 (wc) | Q237 (sc) | van der Waals | 0.4972 | 0.5723 |
| 17 | L24 (mc) | C41 (bb) | H-bond | 0.4891 | 0.4784 |
| 18 | L18 (mc) | R58 (sc) | H-bond | 0.4873 | 0.4642 |
| 19 | N182 (sc) | E262 (sc) | H-bond | 0.4841 | 0.2527 |
| 20 | Y80 (sc) | L149 (sc) | van der Waals | 0.4657 | 0.5431 |

[a] For multiple interaction types, the highest score is shown for clarity. The following abbreviations are used: sc (side-chain), mc (main-chain), wc (whole-chain for vdW only), bb (nucleic acid backbone), and bs (base).

**Table S3.** ProteinPathNetwork residue identification for the PDZ domain, compared with results of Key Interactions Finder (KIF) (2) and Shortest Path Map (SPM) (4) calculations, and available literature data.[a]

| Residue | Reported Impact | ProteinPath (occupancy) | ProteinPath (occupancy + Pearson) | ProteinPath (occupancy + MI) | KIF | SPM |
| --- | --- | --- | --- | --- | --- | --- |
| **N-terminal tail** | | | | | | |
| G303 (5) | High betweenness centrality; centrality shifts significantly with variant | ◐ 90<br>excess +0.4 | ◐ 91<br>excess +1.0 | ◐ 92<br>excess +0.7 | 0.26<br>(64) | |
| E304 (5) | High betweenness centrality; centrality shifts significantly with variant | ◐ 93<br>excess +0.6 | ◐ 95<br>excess +0.9 | ◐ 97<br>excess +0.7 | 0.30<br>(73) | ✓ |
| I307 (5) | High betweenness centrality; centrality shifts significantly with variant | ◐ 82<br>excess −0.9 | ◐ 87<br>excess +0.7 | ◐ 91<br>excess +0.9 | 0.27<br>(67) | ✓ |
| **β1 / β1–β2 loop** | | | | | | |
| R312 (6) | Mean $\lvert\Delta\Delta G_{bind}\rvert$ larger than at the binding-interface residues | ✓ 50 (hub)<br>excess −4.2 | ✓ 49 (hub)<br>excess −4.7 | ✓ 47 (hub)<br>excess −4.1 | 0.39<br>(85) | |
| R318 (6) | Mean $\lvert\Delta\Delta G_{bind}\rvert$ larger than at the binding-interface residues | ✓ 75 (hub)<br>excess +0.1 | ✓ 67 (hub)<br>excess −0.7 | ✓ 71 (hub)<br>excess +0.2 | 0.49<br>(94) | ✓ |
| G319 (6) | Surface site with allosteric mutations | – 44<br>excess +0.2 | – 38<br>excess −0.2 | – 44<br>excess 0.0 | 0.06<br>(11) | |
| **Binding site (GLGF loop, β2)** | | | | | | |
| F325 (7) | Emphasized in contact network | sink | sink | sink | 0.31<br>(75) | ✓ |

| | | | | | |
|---|---|---|---|---|---|
| N326 (7) | Emphasized in contact network | ✓ 48<br>(bottleneck)<br>excess +0.9 | ✓ 66<br>(bottleneck)<br>excess +1.8 | – 49<br>excess +0.8 | 0.18<br>(45) |
| I327 (7) | Emphasized in contact network | sink | sink | sink | 0.43<br>(91) |
| I328 (7) | Emphasized in contact network (as V328) | sink | sink | sink | 0.29<br>(70) |
| G329 (6; 7) | Mean $\lvert\Delta\Delta G_{bind}\rvert$ larger than at the binding-interface residues; Emphasized in contact network | – 36<br>excess +0.2 | – 11<br>excess 0.0 | – 29<br>excess 0.0 | 0.32<br>(76) |
| G330 (5; 6; 8) | Point mutation alters ligand-binding preferences; mean $\lvert\Delta\Delta G_{bind}\rvert$ larger than at the binding-interface residues | ✓ 74<br>(bottleneck)<br>excess +2.7 | ✓ 86<br>(bottleneck)<br>excess +6.2 | ✓ 85<br>(bottleneck)<br>excess +6.1 | 1.00<br>(100) |
| **β2–β3 loop** | | | | | |
| E331 (7) | Contacts altered by Y397 phosphorylation | sink | sink | sink | 0.35<br>(83) |
| D332 (6) | Surface site with allosteric mutations | – 25<br>excess +0.2 | – 31<br>excess +0.3 | – 23<br>excess +0.1 | 0.05<br>(7) |
| G333 (6) | Surface site with allosteric mutations | – 25<br>excess −1.4 | – 28<br>excess −1.3 | – 25<br>excess −1.6 | 0.17<br>(41) |
| E334 (6; 7; 9) | More flexible (NMR) when the peptide is removed; contacts altered by Y397 phosphorylation; surface site with allosteric mutations. | ✓ 91<br>(bottleneck)<br>excess +6.1 | ◐ 80<br>excess +1.8 | ◐ 80<br>excess +2.4 | 0.54<br>(95) |
| G335 (9) | More flexible (NMR) when the peptide is removed | – 42<br>excess +0.1 | – 25<br>excess 0.0 | – 43<br>excess +0.2 | 0.28<br>(70) |

| | | | | | | |
|---|---|---|---|---|---|---|
| **β3** | | | | | | |
| I336 (6; 7) | Mean $\lvert\Delta\Delta G_{bind}\rvert$ larger than at the binding-interface residues; Emphasized contact network | ✓ 97 (hub)<br>excess +4.8 | ✓ 100 (hub + bottleneck)<br>excess +14.2 | ✓ 99 (hub + bottleneck)<br>excess +7.7 | 0.68 (98) | |
| F337 (7) | Emphasized in contact network | ✓ 96 (hub + bottleneck)<br>excess +7.2 | ✓ 97 (hub + bottleneck)<br>excess +10.6 | ✓ 93 (hub + bottleneck)<br>excess +3.5 | 0.42 (90) | ✓ |
| I338 (7) | Emphasized in contact network | ✓ 98 (hub)<br>excess +4.1 | ✓ 97 (hub)<br>excess +3.8 | ✓ 97 (hub + bottleneck)<br>excess +5.7 | 0.18 (49) | |
| S339 (7) | Emphasized contact network | sink | sink | sink | 0.23 (59) | |
| F340 (6) | Surface site with allosteric mutations | ✓ 54 (bottleneck)<br>excess +1.0 | ✓ 55 (bottleneck)<br>excess +0.9 | ✓ 62 (bottleneck)<br>excess +1.2 | 0.11 (19) | |
| I341 (6) | Surface site with allosteric mutations | ✓ 89 (hub)<br>excess −1.6 | ✓ 93 (hub)<br>excess −1.5 | ✓ 95 (hub)<br>excess +1.1 | 0.17 (43) | |
| L342 (6) | Surface site with allosteric mutations | – 57<br>excess −0.4 | – 56<br>excess −0.5 | – 54<br>excess −0.4 | 0.12 (20) | |
| **α1–β4** | | | | | | |
| D348 (6) | Surface site with allosteric mutations | – 52<br>excess −0.8 | – 56<br>excess −0.6 | – 55<br>excess −0.7 | 0.08 (15) | |
| L349 (7) | Emphasized in contact network | – 10<br>excess 0.0 | – 11<br>excess 0.0 | – 9<br>excess 0.0 | 0.04 (6) | |
| G351 (6) | Surface site with allosteric mutations | – 10<br>excess −1.0 | – 11<br>excess −0.6 | – 21<br>excess −1.1 | 0.17 (38) | |
| E352 (6) | Surface site with allosteric mutations | – 31<br>excess −0.8 | – 29<br>excess −0.5 | – 36<br>excess −1.0 | 0.17 (42) | ✓ |
| R354 (6) | Surface site with allosteric mutations | ◐ 83<br>excess −1.1 | ◐ 85<br>excess −0.2 | ◐ 85<br>excess −0.3 | 0.75 (99) | |

| | | | | | | |
|---|---|---|---|---|---|---|
| K355 (6; 7) | Surface site with allosteric mutations; Emphasized in contact network | – 70<br>excess −0.9 | ◐ 88<br>excess +3.0 | ◐ 87<br>excess +2.2 | 0.15<br>(32) | |
| G356 (7) | Emphasized in contact network | – 21<br>excess −0.3 | – 47<br>excess −0.8 | – 42<br>excess −1.0 | 0.12<br>(21) | ✓ |
| D357 (6; 9) | More flexible (NMR) when the peptide is removed; mean $\lvert\Delta\Delta G_{bind}\rvert$ larger than at the binding-interface residues | ✓ 97 (hub)<br>excess +4.7 | ✓ 99 (hub + bottleneck)<br>excess +11.2 | ✓ 100 (hub + bottleneck)<br>excess +7.4 | 0.24<br>(60) | ✓ |
| I359 (7; 9) | More flexible (NMR) when the peptide is removed; Emphasized in contact network | ✓ 78 (hub)<br>excess +0.9 | ✓ 82 (hub + bottleneck)<br>excess +3.5 | ✓ 78 (hub + bottleneck)<br>excess +2.2 | 0.36<br>(83) | ✓ |
| **β5–α2** | | | | | | |
| V362 (7) | Emphasized in contact network | ✓ 69 (hub)<br>excess −0.6 | ✓ 74 (hub)<br>excess −0.7 | ✓ 68 (hub)<br>excess −0.3 | 0.44<br>(93) | |
| N363 (6) | Surface site with allosteric mutations | – 23<br>excess −0.1 | – 36<br>excess 0.0 | – 34<br>excess 0.0 | 0.33<br>(79) | |
| D366 (6) | Surface site with allosteric mutations | – 32<br>excess +0.3 | – 32<br>excess +0.2 | – 38<br>excess +0.4 | 0.08<br>(13) | |
| L367 (7) | Emphasized contact network | ✓ 85 (hub)<br>excess +0.8 | ✓ 77 (hub)<br>excess +0.5 | ✓ 74 (hub)<br>excess +0.5 | 0.27<br>(68) | |
| S371 (6; 7) | Surface site with allosteric mutations; Emphasized in contact network | ✓ 65 (bottleneck)<br>excess +1.4 | – 58<br>excess +0.7 | – 45<br>excess +0.6 | 0.41<br>(89) | |
| H372 (5; 8) | Point mutation alters ligand-binding preferences | sink | sink | sink | 0.67<br>(97) | |

| | | | | | | |
|---|---|---|---|---|---|---|
| E373 (6) | Mean $\|\Delta\Delta G_{bind}\|$ larger than at the binding-interface residues | – 28<br>excess +0.1 | – 39<br>excess +0.1 | – 32<br>excess +0.1 | 0.06<br>(10) | |
| Q374 (6) | Surface site with allosteric mutations | – 37<br>excess −0.3 | – 11<br>excess −0.7 | – 9<br>excess −0.5 | 0.19<br>(52) | |
| A375 (6; 7) | Mean $\|\Delta\Delta G_{bind}\|$ larger than at the binding-interface residues; Emphasized in contact network | ◐ 92<br>excess +5.7 | – 54<br>excess +1.0 | ◐ 86<br>excess +3.2 | 0.35<br>(82) | |
| A376 (7) | Emphasized in contact network | sink | sink | sink | 0.15<br>(35) | |
| I377 (6) | Surface site with allosteric mutations | – 29<br>excess +0.1 | – 26<br>excess −0.1 | – 19<br>excess −0.1 | 0.14<br>(28) | |
| G/E383 (6) | Surface site with allosteric mutations | – 10<br>excess 0.0 | – 35<br>excess +0.2 | – 9<br>excess 0.0 | 0.19<br>(51) | ✓ |
| **β6 / α3** | | | | | | |
| V386 (7) | Emphasized in contact network | ✓ 62 (hub)<br>excess −3.1 | ✓ 73 (hub)<br>excess −3.6 | ✓ 67 (hub)<br>excess −2.2 | 0.32<br>(77) | ✓ |
| Q391 (6) | Surface site with allosteric mutations | ✓ 58 (hub)<br>excess −4.6 | ✓ 64 (hub)<br>excess −4.8 | ✓ 65 (hub)<br>excess −4.2 | 0.18<br>(50) | ✓ |
| Y392 (5; 6) | High betweenness centrality; centrality shifts significantly with variant; surface site with allosteric mutations | ✓ 91 (hub)<br>excess −7.5 | ✓ 98 (hub)<br>excess +1.3 | ✓ 98 (hub)<br>excess −2.5 | 0.31<br>(74) | ✓ |
| K393 (6) | Surface site with allosteric mutations | – 10<br>excess −1.1 | – 42<br>excess −2.1 | – 21<br>excess −1.3 | 0.08<br>(14) | |
| E395 (10) | Mutation reduces peptide-binding affinity | – 44<br>excess +0.2 | – 11<br>excess −0.1 | – 39<br>excess −0.1 | 0.18<br>(50) | |

| | | | | | | |
|---|---|---|---|---|---|---|
| Y397 (5; 7; 9) | Affects ligand affinity; phosphorylation alters its contacts with E331 and E334; high betweenness centrality that shifts with variant | ✓ 100 (hub + bottleneck)<br>excess +10.3 | ✓ 96 (hub)<br>excess +2.6 | ✓ 96 (hub)<br>excess +3.1 | 0.30 (72) | ✓ |
| R399 (10) | Mutation reduces peptide-binding affinity | ✓ 79 (bottleneck)<br>excess +2.6 | – 51<br>excess +0.2 | – 56<br>excess +0.6 | 0.18 (47) | |
| E401 (10) | Mutation reduces peptide-binding affinity | ◐ 81<br>excess +1.7 | ◐ 94<br>excess +3.5 | ◐ 88<br>excess +3.3 | 0.13 (24) | |
| **C-terminal tail** | | | | | | |
| S409 (5) | High betweenness centrality; centrality shifts significantly with variant | – 33<br>excess +0.1 | – 61<br>excess +0.7 | – 58<br>excess +0.6 | 0.23 (57) | |
| G410 (5) | High betweenness centrality; centrality shifts significantly with variant | – 71<br>excess +0.3 | – 79<br>excess −0.6 | – 79<br>excess +0.9 | 0.30 (71) | |

[a] Symbols refer to ✓ hub or bottleneck (role in brackets); ◐ top 20% betweenness but not significant against the random-sink null; – neither. Number presented is the betweenness percentile for PPN and KIF classification score percentile for KIF (100 = top). Excess values are reported in relation to the median of the random-sink null. Non-covalent interactions were included with occupancy > 0.5. “ProteinPath” is short for ProteinPathNetwork.
